# Haplotype-resolved genome assembly of the Australian mulloway (*Argyrosomus japonicus*)

**DOI:** 10.64898/2026.12.17.775036

**Authors:** Matthew Freeman, Julian Hughes, Alistair Becker, Sankar Subramanian

**Author notes:** Address for correspondence: Sankar Subramanian, School of Science, Engineering, and Technology, University of the Sunshine Coast, 1 Moreton Parade, Petrie QLD 4502, Australia.

## Abstract

Mulloway (*Argyrosomus japonicus*) is a saltwater fish species found in Australia and distributed across the Pacific and Indian Oceans. It is an important target species for recreational, commercial and cultural fisheries in Australian estuaries and coastal regions… Whole-genome data provide an ideal resource for understanding fine-scale genetic structure among populations and is useful for fisheries management approaches such as stocking, where the translocation of genes and outbreeding depression is a risk. As a complete nuclear genome sequence for Australian mulloway is currently unavailable, the primary aim of this study was to generate a high-quality reference genome. Using Hi-C and HiFi sequencing technologies, the genome sequence data reads were generated, which were used to reconstruct the whole genome through *de novo* assembly at the chromosomal level. The resulting high-quality haplotype-resolved genome assembly has a total size of 696 Mb, with scaffold and contig N50 values of 30.46 Mb and 19.59 Mb, respectively. Benchmarking Universal Single-Copy Orthologs (BUSCO) analysis showed completeness scores of 99.7% for the genome and 99.6% for the proteome. Compleasm benchmarking produced similarly high completeness scores of 99.9% and 99.7% for the genome and proteome, respectively. Genome annotation identified 23,295 protein-coding genes. This study will provide a foundation for resequencing mulloway from various locations, which will help to understand the genetic structure, evolution of those populations and sustainable management of the species.

## Introduction

Mulloway (*Argyrosomus japonicus*) belongs to the family Sciaenidae family of ray-finned fish belonging to the order Acanthuriformes, distributed across the Pacific and Indian Oceans. The *de novo* chromosome-level genome assemblies of many Sciaenid fish have been reported in the past decade(Cai, et al. 2019; Chen, et al. 2019; Xu, Zhang, et al. 2021; Xu, Li, et al. 2021; Zhao, et al. 2021; Xu, et al. 2022; Yekefenhazi, et al. 2022; Papadogiannis, et al. 2023; Jackson and Rhode 2024; Xu, et al. 2024; Jiang, et al. 2025; Liu, et al. 2025; Lai, et al. 2026). The genomes of mulloway (*Argyrosomus japonicus*) from China have been assembled using the *de novo* method (Zhao, et al. 2021; Jackson and Rhode 2024). The species has economic, social and ecological importance around the world for commercial fisheries, recreational fisheries and aquaculture (Zhao, et al. 2021; Jackson and Rhode 2024; Becker, et al. 2026).

In Australia, mulloway are distributed from the Gascoyne region of Western Australia, around the southern mainland coastline and along the eastern seaboard to the Wide Bay–Burnett region of Queensland (Silberschneider, et al. 2009). Mulloway support important recreational (Taylor, et al. 2025) and commercial (Earl, et al. 2023) fisheries throughout their range, as well as a smaller Aboriginal cultural fishery (Schnierer and Egan 2015). Fisheries targeting mulloway are managed through a combination of input and output controls across the different jurisdictions to ensure sustainable harvest (Earl, et al. 2023). In New South Wales (NSW), the jurisdiction responsible for most of the harvest in Australia, the species’ stock has been historically assessed as ‘depleted’ (Earl, et al. 2020), and more recently ‘recovering’ (Earl, et al. 2023). As a consequence, increasingly restrictive management measures for both recreational and commercial fisheries have been implemented (Earl, et al. 2023). In addition, NSW operates a mulloway stocking program aimed at enhancing recreational fishing opportunities in selected estuaries considered to have limited natural recruitment (Becker, et al. 2026).

Given the broad geographic distribution of mulloway and the multiple jurisdictions responsible for their management, a better understanding of population connectivity and stock structure is important for informing effective fisheries management (Brown, et al. 2026). This information is also relevant to fisheries enhancement programs, which often rely on wild-caught broodfish, with hatchery-reared offspring subsequently released into multiple locations, potentially distant from their broodfish collection sites. Where populations are genetically differentiated and natural gene flow is limited, translocation of hatchery-reared offspring between populations may disrupt locally adapted gene complexes and increase the risk of outbreeding depression (Gilk, et al. 2004).

Previous studies used a handful of microsatellites, mitochondrial markers, or a limited number of Single Nucleotide Polymorphisms (SNPs) to study the genetic structure of various estuarine populations (Archangi 2008; Barnes, et al. 2016; Brown, et al. 2026). Such a restricted number of genetic markers could capture only the deep genetic structure between populations, which could only be useful to examine the structure among the samples from distant locations. To examine the fine-scale genetic structure of fish populations from different estuaries, Whole Genome Sequencing (WGS) is needed, as it produces a few million SNPs. To generate the WGS data, we must sequence and assemble the first genome of an Australian fish species, which will then be used as a reference genome.

The present study is aimed at the development of genomic resources for the Australian mulloway (*Argyrosomus japonicus*). The complete genomes of population at fine spatial scales (among estuaries) may be useful in determining subtle genetic differentiation that may be occurring given the recently revealed levels of estuarine fidelity in southern Australia (Hughes, et al. 2022; Brown, et al. 2026) which may have relevance for stock enhancement programs. However, the first genome of Australian mulloway has not been sequenced. This is a prerequisite for resequencing the whole genomes of mulloway populations from various estuaries.

Therefore, the main aim of this study is to assemble the first Australian mulloway genome and to annotate the *de novo* genome sequence to create the first Australian mulloway reference genome for the purpose of supporting further population genetic studies. The genome assembled in this study could be used as a reference genome for future genome resequencing studies to map genetic variants of mulloway populations.

## Methods

### Sample Collection

The collection of two female (sex method determination: dissection) wild caught Australian *Argyrosomus japonicus* (common name: mulloway) (taxon id: 448029) (Sample 1. bioplatform_sample_id: 102.100.100/614729, Sample 2. bioplatform_sample_id: 102.100.100/614735) from a shallow open estuary using the method of gill netting, from the Hunter River, New South Wales, Australia (32°49’47.7”S 151°41’40.6”E). The tissue samples were preserved in 95% Ethanol at -14 °C.

### Genome Sequencing

The liver, heart, and gill tissues of the female wild-caught mulloway samples were used for sequencing the genome based on three different technologies: PacBio (HiFi), Illumina (Hi-C), and Illumina RNA-seq (transcriptome). At the Australian Genome Research Facility (AGRF), the PacBio Revio system was used to sequence PacBio HiFi reads with the PACBIO SMRT (Single Molecule, Real-Time), SMRTbell Prep Kit 3.0 library kit, Revio SPRQ sequencing plate, library selection size fractionation, and DNA treatment consisting of shearing. The Illumina Hi-C reads were sequenced at the Biomolecular Resource Facility (BRF), Canberra, with the Illumina NovaSeq X using the 10B flow cell, the Arima-HiC 2.0 with restriction digestion library selection, and 8 PCR cycles. The AGRF also sequenced the Illumina short-read (illumina-transcriptomics) using the Illumina NovaSeq X Plus with the flow cell 25B-300 and the library protocol Illumina Stranded mRNA.

The mulloway sample (bioplatform_sample_id: 102.100.100/614729) was used for both PacBio HiFi reads and Illumina Hi-C to maintain continuity during genome assembly; the sizes of PacBio HiFi reads and Illumina Hi-C are 27.56 GiB and 75.68 GiB, respectively. Illumina short-read (Illumina-transcriptomics) size is 71.25 GiB and used the second sample (bioplatforms_sample_id: 102.100.100/614735), the two-sampling method had no effect on the quality of the assembly or subsequent annotation of the Australian mulloway reference genome (Raw read data in table 2).

### *De novo* Genome Assembly, Curation and Analysis

The genome assembly was completed on the Pawsey Supercomputer with a dedicated OceanGenome-ref-genomes pipeline (v. pre-release) (OceanOmics OceanGenomes ref), adapted from the Vertebrae Genome project Galaxy pipeline (Jong), and converted to Nextflow (ver. 25.4.6) (Di Tommaso, et al. 2017), built onto the nf-core template (Ewels, et al. 2020). This pipeline is primarily designed around hifiasm (Cheng, et al. 2021; Cheng, et al. 2024; hifiasm 2026), which is capable of haplotype-resolved assemblies of diploid genomes without parental data (Cheng, et al. 2022), and the chromosome scaffolding is completed with YaHS (Zhou, et al. 2023). The OceanGenome-ref-genomes is a custom pipeline capable of *de novo* genome assembly by processing raw HiFi and Hi-C data. The workflow profile was run on Singularity on the Pawsey server, producing haplotype 1 (HAP1) and haplotype 2 (HAP2) along with assessments of relevant statistical outputs, including Gfastats statistics (Formenti, et al. 2022). The programs that made up the OceanGenome-ref-genomes (v. pre-release) pipeline (OceanOmics OceanGenomes ref) are listed in Supplementary Table S1.

We then manually curated the genome using the program PretextView (PretextGraph 2026; PretextMap 2026; PretextView 2026), allowing for the manipulation of a visual map of the two parental chromosomes/haplotypes (HAP1 & HAP2). The two haplotypes consisting of 24 chromosomes were refined, e.g., the correction of inverted Hi-C contact diagonals, contigging (incorrectly joined sequences), and contamination (sequences from non-target organisms) errors, which were also corrected to increase continuity of the contact map. The output from the manually curated (PretextView corrected) step was input into the OceanGenomes-post-curation pipeline, a Nextflow DSL2 pipeline for quality control and validation of the genome assemblies. The BUSCO scores of the genome assembly were assessed at the end of the pipeline run.

The mitochondrial genome was also assembled and annotated using the OceanGenomes-Mitogenomes pipeline (Oceanomics OceanGenomes), consisting of an nf-core collection of workflows (Ewels, et al. 2020), utilising Bioconda (Grüning, et al. 2018), Biocontainers (da Veiga Leprevost, et al. 2017) projects, and executed with Nextflow v25.04.6 (Di Tommaso, et al. 2017). This pipeline assembled and annotated the PacBio HiFi reads. The program Geneious was used to add the control region D-loop and touch up the nomenclature of the annotation.

### Repetitive Elements Identification

Two programs were used to evaluate genome sequences for tandem repeats within sequences: RepeatModeler2 and RepeatMasker (Flynn, et al. 2020). This allowed for the identification or annotation of repetitive elements and helped find the repeat elements present in the mulloway Genome assembly.

### Genome Annotation

The annotation of the sequences was completed with BRAKER4 (Krall and Hoff 2026) using the RNA-Seq and protein data (ETP mode) pipeline (Gabriel, et al. 2024). GeneMark-ETP program is trained on RNA-Seq and proteins evidence (Bruna, et al. 2024), and AUGUSTUS (Stanke, et al. 2008) is trained on high-confidence GeneMark-ETP predictions. The final annotation output consists of a merge of AUGUSTUS and GeneMark-ETP predictions called TSERBRA (Gabriel, et al. 2021). An assessment of the genome and proteome was completed using both BUSCO (Manni, et al. 2021) and compleasm (Huang and Li 2023). BUSCO and compleasm used the database actinopterygii_odb12. BRAKER4 was applied and completed on HAP1 and HAP2.

### Comparative analysis

A local sequence alignment with Minimap2 (Li 2018) was completed on the assembled genome (HAP1 and HAP2) and then compared to the Chinese mulloway (*Argyrosomus japonicus*) (GCA_015710095.1). The BUSCO scores of the genome assembly and annotation were also completed to gain an oversight of the completeness of the assembly/annotation of both HAP1 and HAP2.

The phylogenetic relationships among Sciaenid and other fish species were examined. Using OrthoFinder (Emms and Kelly 2019), single-copy orthologs were found within 12 complete genome assemblies. From this, a concatenated CDS and protein alignment was made for each species into a single fasta file. The following Species was used within the OrthoFinder run included; big headed croaker (*Collichthys luciduscds*, GCA_004119915.2), yellow drum (*Nibea albiflora*, GCA_014281875.1), large yellow croaker (*Larimichthys crocea*, GCF_000972845.2), Asian sea bass (*Lates calcarifer*, GCF_001640805.2), zebrafish (*Danio rerio*, GCF_049306965.1), Japanese rice fish (*Oryzias latipes*, GCF_053564925.1), puffer fish (*Takifugu rubripes*, GCF_901000725.3), European sea bass (*Dicentrarchus labrax,* GCF_905237075.1), three-spined stickleback (*Gasterosteus aculeatus*, GCF_964276395.1), Argyrosomus regius (Gene ID: AregG20094.1), Chinese mulloway (*Argyrosomus japonicus*) and Australian mulloway (*Argyrosomus japonicus*, FAjapHN19). The program ModelTest-NG (Darriba, et al. 2020) was used to find the best evolutionary model. The maximum likelihood phylogeny (Felsenstein 1981) was constructed using RAXML-NG (Kozlov, et al. 2019) by employing the best model identified by ModelTest-NG. A bootstrap of 100 (note: this will be increased to 1000 for future publication) was used to determine the statistical confidence for the nodes.

The tree topology obtained from RAXML-NG was subsequently used as the input for MCMCtree (Yang and Rannala 2006; Reis and Yang 2011) to get a time-calibrated phylogeny. Following Zhao et al. (Zhao, et al. 2021), three fossil calibrations were used to linearise the tree. The calibrations were the divergence between: *Dicentrarchus labrax* vs *Larimichthys crocea* (66.3-138.6 MYA), *Larimichthys crocea* vs *Lates calcarifer* (98.4 – 115.2 MYA), and *Larimichthys crocea* vs *Oryzias latipes* (98.4 – 115.2 MYA). The divergence between *Danio rerio* and *Oryzias latipes* (203.5 – 237.2 MYA) was used as the root age, which was also obtained from TimeTree (Kumar, et al. 2022)(Figure 1B). The MCMCTree settings used were: burnin = 2000000, sampfreq = 1000, nsample = 20000, and the root age of 150-160 MYA.

**Figure 1.**
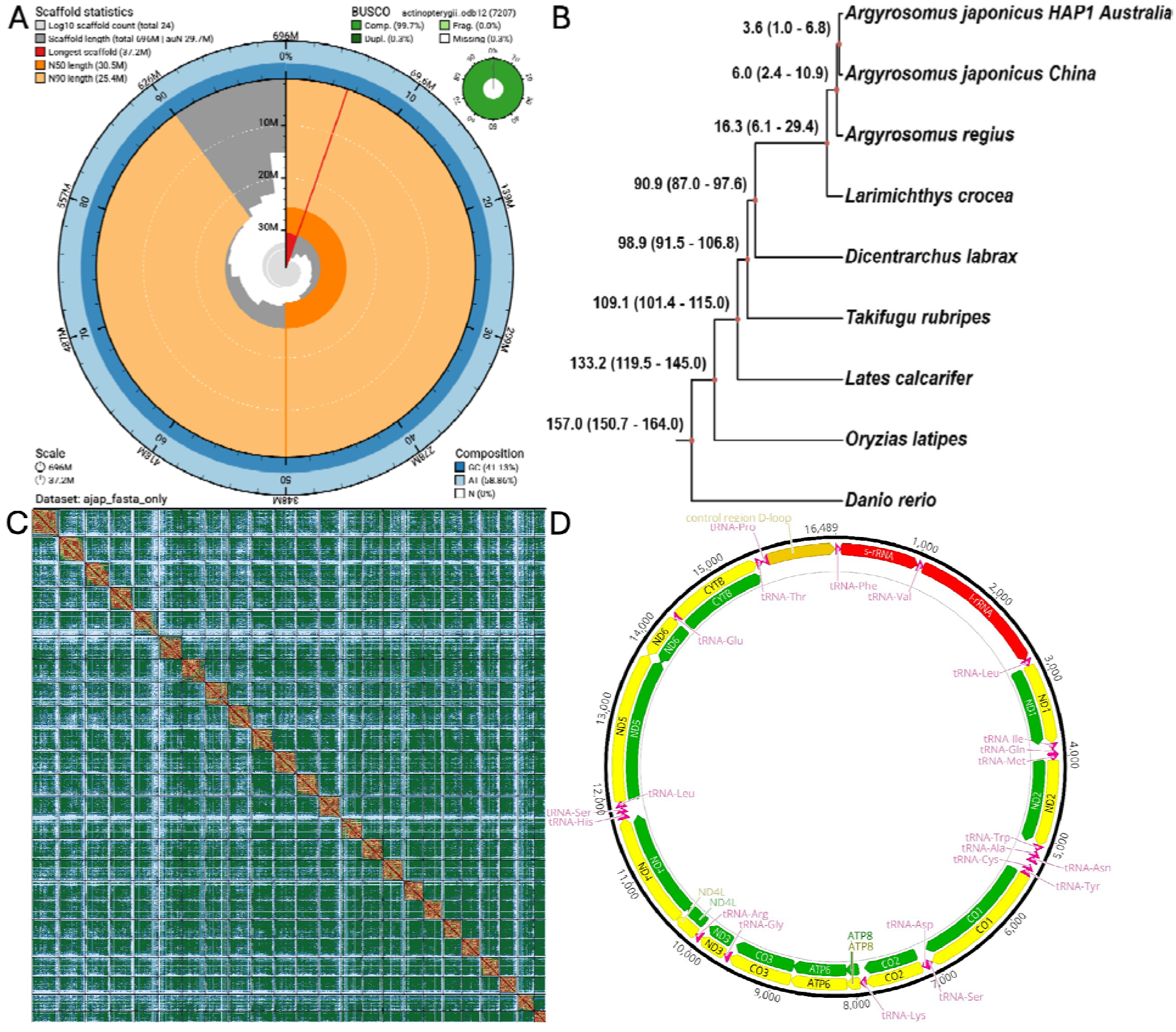
A) Genome assembly of Australian Mulloway haplotype 1 snail plot with BUSCO statistics, generated with BlobToolKit. B) Time-calibrated phylogeny of 12 teleost species with RAxML-NG and MCMCTree, root age of 1.5-1.6. Node labels represent posterior mean divergence times (Ma), with 95% HPD CI shown in parentheses (divergence times (95% HPD CI)). C) Curation of HAP1. D) Mitochondrial genome assembly of the Australian mulloway from raw HiFi reads

### Genomic Diversity

The genomic diversity was investigated for the Australian mulloway (HAP1 and HAP2) (*Argyrosomus japonicus*), Chinese mulloway (China) (*Argyrosomus japonicus*), and meagre (Regius) (*Argyrosomus regius*), to find the synonymous (dS) and nonsynonymous (dN) substitutions and the dS/dN ratio. OrthoFinder was used to find single-copy orthologues of Australian mulloway, Chinese mulloway, and meagre. Every single-copy orthologous protein was aligned using *Muscle* (Edgar 2004), and then the aligned protein sequences were translated into coding nucleotide sequences (CDS). After concatenating all CDS, the synonymous (dS) and nonsynonymous (dN) substitutions were computed using *PAML* (Yang 2007).

## Results and Discussion

### Genome Assembly and Analysis

The quality of the three main pipeline stages, namely the assembly, scaffolding, and curation, was assessed. The Gfastats program was used to assess the assembly size, number of contigs, N50, L50, etc (Formenti, et al. 2022). The BUSCO (Benchmarking Universal Single-Copy Orthologs) method was employed to assess the completeness of the genome compared to an established database of genes (actinopterygii_odb12) from already sequenced genome assemblies of ray-finned fish (Actinopterygii) (Manni, et al. 2021). The BUSCO completeness score of the Australian mulloway after curation was 99.7% and 99.6%, for HAP1 and HAP 2 (Table 1).

**Table 1.** Statistics of nuclear genome assembly, annotation, and repeat elements with haplotypes 1 and 2 of the Australian mulloway(*Argyrosomus japonicus*) (FAjapHN19).

| Category | Metric | HAP1 | HAP2 |
|---|---|---|---|
| PacBio HiFi (raw data) | Total number of long reads | 63,538,965,022 | 63,538,965,022 |
|  | Total number of reads | 5,933,611 | 5,933,611 |
|  | Size (GiB) | 27.56 GiB | 27.56 GiB |
| Illumina Hi-C (raw data) | Total number of read | 1,133,061,120 | 1,133,061,120 |
|  | Total bp | 182,422,840,320 | 182,422,840,320 |
|  | Size (GiB) | 75.68 GiB | 75.68 GiB |
| Illumina RNAseq (raw data) | Total number of reads | 1,055,798,424 | 1,055,798,424 |
|  | Total bp | 158,369,763,600 | 158,369,763,600 |
|  | Size (GiB) | 71.26 GiB | 71.26 GiB |
| Genome assembly statistics | Assembly size (bp) | 695,999,969 | 673,442,829 |
|  | Number of scaffolds | 24 | 24 |
|  | Scaffold N50 (bp) | 30,456,551 | 29,454,063 |
|  | Largest scaffold (bp) | 37,224,832 | 36,495,546 |
|  | Smallest scaffold (bp) | 15,054,087 | 15,124,384 |
|  | Number of contigs | 135 | 87 |
|  | Contig N50 (bp) | 19,589,696 | 23,323,163 |
|  | Largest contig (bp) | 31,981,743 | 33,080,468 |
|  | Smallest contig (bp) | 30198 | 40712 |
|  | GC (%) | 41.13% | 41.10% |
|  | Percent gaps | 0.003% | 0.002% |
|  | Largest gap in scaffolds | 200 | 200 |
|  | Smallest gap in scaffolds | 200 | 200 |
| BUSCO completeness (GENOME) | BUSCO Complete Busco (C) | 99.7% (7184) | 99.6% (7179) |
| actinopterygii_odb12 | BUSCO Single-copy (S) | 99.3% (7160) | 99.3% (7159) |
| 7,207 BUSCOs, 75 Genomes | BUSCO Duplicated (D) | 0.3% (24) | 0.3% (20) |
|  | BUSCO Fragmented (F) | 0.0 (2) | 0.0 (3) |
|  | BUSCO Missing (M) | 0.3 (21) | 0.3 (25) |
| Genome annotation (PROTEIN) | BUSCO Complete Busco (C) | 99.6% (7178) | 99.5% (7174) |
| actinopterygii_odb12 | BUSCO Single-copy (S) | 98.9% (7126) | 98.9% (7125) |
| 7,207 BUSCOs, 75 Genomes | BUSCO Duplicated (D) | 0.7% (52) | 0.7% (49) |
|  | BUSCO Fragmented (F) | 0.2% (13) | 0.2% (14) |
|  | BUSCO Missing (M) | 0.2% (16) | 0.3% (19) |
| Annotation assembly statistics | Genes | 23,295 | 23,227 |
|  | Gene Transcripts (w/ Isoforms) | 33,376 | 33,218 |
|  | Introns | 388,842 | 388,521 |
|  | Exons | 422,218 | 421,739 |
|  | Mean transcripts per gene | 1.43 | 1.43 |
|  | Mean exons per transcript | 12.65 | 12.7 |
|  | Single-exon transcripts | 7.2% (2419) | 7.0% (2,338) |
|  | Multi-exon transcripts | 92.8% (30957) | 93.0% (30,880) |
|  | Mean CDS length | 2,174 | 2,185 |
|  | Mean genomic span | 16,607 | 16,547 |
|  | Median CDS length | 1,464 | 1,464 |
|  | Median genomic span | 7,035 | 7,058 |
| repeat elements | Bases Masked | 27.11% | 25.18% |
|  | Total Interspersed Repeats | 23.86% | 21.83% |
|  | SINE | 0.45% | 0.26% |
|  | LTR | 2.58% | 2.29% |
|  | LINE | 6.43% | 3.05% |
|  | DNA transposons | 5.24% | 5.74% |

The number of contigs stayed consistent during assembly and scaffolding but decreased from 263 to 135 for HAP1 and from 148 to 87 respectively. The assembly length did not vary between assembly and scaffolding but did after curation, which showed a reduction of 3.02% and 1.53% for HAP1 and HAP2, respectively (Table 1). The scaffolds represented within N50 HAP1 showed a 15.22% increase from assembly to scaffolding (25.36Mb to 29.22Mb) and a 20.11% increase from assembly to curation (30.46 Mb), while these differences were 12.8% and 13.2%, respectively, for HAP2. The scaffold had a noticeable increase in gap number and length after curation, and the GC content was stable between the three main assembly stages.

The BUSCO completeness score based on comparing the set of predicted mulloway genes against the curated Actinopterygii database of genes (actinopterygii_odb12) that are expected to be evolutionarily conserved and universally present in single copies across ray-finned fish lineages. Table 1 shows that the data from the assembly step alone showed a 98.6% completeness for both HAP1 and HAP2 (Table 1). While the scaffolding did not improve this, curation resulted in a minimal 1% increase. The final Australian mulloway assembly has a score of 99.7% and 99.6% with genome sizes of 696 Mb and 673.44 Mb, HAP1 and HAP2, respectively (Table 1).

Compared with other haplotype-resolved assemblies of Sciaenid fish, this assembly showed a lower BUSCO score than the Australian mulloway genome. The chromosome level haplotype resolved assembly of *Nibea coibor* had a 98.9% and 97.8% (actinopteryGIi_ODb10) BUSCO score for HAP1 and HAP2 (Yekefenhazi, et al. 2022). The Chinese Bahaba (*Bahaba taipingensis*), which was also a haplotype-resolved assembly, had a BUSCO score of 98.8% and 98.9% reported in each haplotype set (Cui, et al. 2024).

The next step was to identify the gene boundaries, which was accomplished by using the annotation software BRAKER4 (Krall and Hoff 2026). The locations of the exons and introns of the protein-coding and rRNA genes within the Genome were detected using BRAKER4. In this process, the transcriptome or RNA-Seq data were incorporated using the gene prediction tools GeneMark-ETP (Bruna, et al. 2024) and AUGUSTUS (Stanke, et al. 2008). This combined analysis produced a final gene set containing 23,295 protein-coding genes and 33,376 transcripts after filtering for internal stop codons and normalising the CDS. This includes 2,419 (7.2%) single-exon transcripts and 30,957 (92.8%) multi-exon transcripts with a mean CDS length of 2,174 bp. The Chinese mulloway study found 23,730 genes, which is 438 (1.9%) more genes than found within the Australian mulloway (Zhao, et al. 2021).

To identify the repetitive elements, the programs RepeatModeler2 and RepeatMasker were used (Flynn, et al. 2020). Table 2 reveals that the HAP1 assembled mulloway has 188.7 Mb (27.11%) of bases masked (repetitive elements) and total interspersed repeats of 166.10 Mb (23.86%), while HAP2 had 169.55 Mb (25.18%) of bases masked (repetitive elements) and total interspersed repeats of 147.02 Mb (21.83%). The largest proportions of the repeat elements were retroelements and transposons, which accounted for 9.5% (66.14 Mb) and 5.24% (36.48 Mb), respectively. Among the retroelements, LINEs constitute 6.43%, followed by LTR elements with 2.58%.In comparison, the Chinese mulloway assembly had 217.20 Mb (32.24%) of repetitive elements, with transposons accounting for 16.24% (100.43 Mb) (Zhao, et al. 2021). Total repeat element content in other Sciaenid fish varied; *Nibea coibor* had 11.49 Mb (18.31%) (Yekefenhazi, et al. 2022), while the Chinese Bahaba had 177.88 Mb (25.73%) of repetitive content, with DNA transposons as the largest class (Cui, et al. 2024). While Meagre (*Argyrosomus regius)* had 25.86% total repeat elements (Papadogiannis, et al. 2023), the Chinese Mulloway had an increased repetitive content of 35.47% (Zhao, et al. 2021).

**Table 2.** Assembly summary of 24 chromosomes of HAP1, Australian mulloway (*Argyrosomus japonicus*), with the length, number of contigs, and genes per chromosome.

| Chromosome | Length (bp) | Number of genes |
|---|---|---|
| chr1 | 37,224,832 | 981 |
| chr2 | 34,977,961 | 1,301 |
| chr3 | 33,780,349 | 1,190 |
| chr4 | 32,640,724 | 1,123 |
| chr5 | 32,337,758 | 1,096 |
| chr6 | 32,254,147 | 882 |
| chr7 | 31,981,743 | 1,068 |
| chr8 | 31,605,546 | 957 |
| chr9 | 31,422,678 | 905 |
| chr10 | 30,667,026 | 1,213 |
| chr11 | 30,456,551 | 1,152 |
| chr12 | 29,893,437 | 1,136 |
| chr13 | 29,752,069 | 1,108 |
| chr14 | 28,381,079 | 1,195 |
| chr15 | 28,377,825 | 842 |
| chr16 | 28,243,099 | 942 |
| chr17 | 26,715,388 | 860 |
| chr18 | 26,196,343 | 933 |
| chr19 | 25,981,162 | 874 |
| chr20 | 25,894,804 | 939 |
| chr21 | 25,445,264 | 678 |
| chr22 | 23,935,027 | 655 |
| chr23 | 22,781,070 | 787 |
| chr24 | 15,054,087 | 478 |
| Total | 695,999,969 (696 MB) | 23,295 |

The Australian mulloway had 24 chromosomes with an average of 5.63 contigs and an average gene count of 970.63 per chromosome for HAP1 (Table 2). The total contig count was 135. The large chromosomes 1-11 range between 37 Mb and 30 Mb, the medium-sized chromosomes 12 to 21 range between 29 Mb and 25 Mb, and the small ones are chromosomes 22 to 24 with sizes <25 Mb.

The BUSCO completeness score, based on comparing the set of predicted mulloway genes against the curated Actinopterygii database of genes (actinopterygii_odb12) within HAP1, had a score of 99.7%, with very low fragmentation (0%), duplication (0.3%), and missing percentages (0.3%). The output from the OceanGenome-ref-genomes pipeline was then manually curated using the program PretextView. It is an editor that allows for the manipulation of a visual map of the two parental chromosomes. Therefore, the map edited contained both haplotypes 1 and 2 (HAP1 and HAP2). Contact map of HAP1 (Figure 1, C).

Using the program MCMCtree (Yang and Rannala 2006; Reis and Yang 2011) the divergence times between the taxa were estimated after calibrating the above phylogenetic tree with three fossil calibrations (see methods). This revealed that the Australian and Chinese mulloways separated around 3.9 million years ago (Mya). The meagre (*Argyrosomus regius*) diverged from the mulloways 7.0 Mya. The node containing the Sciaenid fish (*Nibea albiflora*, *Collichthys lucidus*, *Larimichthys crocea*, *Argyrosomus regius and Argyrosomus japonicus*) separated from other groups around 27.3 Mya (Figure 1, B).

The Chinese mulloway assembly had a timing between *Danio rerio* and *Oryzias latipes* of 155.7 MYA (Zhao, et al. 2021). In two other studies, this timing was largely increased to 180.0–264.0 Mya (Wang, et al. 2022), while another study had 206-264 Mya (Lu, et al. 2025). Sciaenidae family, which includes *Argyrosomus japonicus*, *Argyrosomus regius*, *Nibea albiflora*, *Collichthys lucidus*, and *Larimichthys crocea*, had a node that diverged 90.3 Ma from Dicentrarchus (*Dicentrarchus labrax*) (Figure 1B), which is exceptionally close to the median reported in other papers, 89.0 Ma (Zhao, et al. 2021) and 96.66 Ma (Betancur-R, et al. 2017). Another comparable result is the node of *Collichthys lucidus* and *Larimichthys crocea,* which shows a median of 12.4 MYA (Figure 1 B). While one of the previous studies reported 14.5 MYA (Papadogiannis, et al. 2023), the other reported 30.3 MYA (Zhao, et al. 2021).

The mitochondrial genome was also assembled from the PacBio HiFi reads, annotated, and assessed for completeness. The total sequence length of the Australian mulloway mitogenome (*Argyrosomus japonicus)* was 16,489 bp (Figure 1D), which is similar in size (16,496) to the Chinese mulloway (*Argyrosomus japonicus)* (NC_017610.1).

### Mulloway Genome Comparison

To estimate the divergence between the nuclear genomes of Australian and Chinese mulloways, the whole genomes were aligned using the aligner minimap2 (Li 2018). This revealed a 99.66% similarity between the two, suggesting only a 0.34% difference amounting to 2.11Mb nucleotides (Table 3). The comparison between the pair of homologous chromosomes (HAP1 and HAP2) of the Australian mulloway showed only a 0.09% difference. This is similar to the difference (0.08%) observed between two Chinese mulloway genomes. Therefore, the divergence between Chinese and Australian mulloways is 3.8 to 4.3 times higher than that within the respective mulloway populations. The diversity among the protein-coding genes of mulloway populations using the synonymous (dS) and nonsynonymous (dN) sites was also estimated. The results show that the dS estimates were 0.13% and 0.15% for within Australian and within Chinese mulloways, respectively. The dN estimates were 0.03% and 0.04%, respectively. The dS and dN diversity between the two populations were 0.58% and 0.12%, respectively.

**Table 3.** Comparison between the Australian mulloway primary chromosomes (HAP1), secondary chromosomes (HAP2), and the Chinese mulloway Chromosomes (CHN1 - GCA_040802145.1 and CHN2 - GCA_015710095.1), with the identity scores, diversity at synonymous sites (dS) and Nonsynonymous sites (dN).

| Comparison |  | Diversity (%) |  |  |
| Pop1 | Pop2 | Genome | dS | dN |
|---|---|---|---|---|
| HAP1 | HAP2 | 0.09 | 0.13 | 0.03 |
| CHN1 | CHN2 | 0.08 | 0.15 | 0.04 |
| AUS | CHN | 0.34 | 0.58 | 0.12 |

## Conclusion

This study has combined second and third-generation sequencing technologies from Illumina and PacBio technologies to assemble and annotate the first high-quality genome of the Australian mulloway. Using these technologies, we generated genome sequence data that were used to reconstruct a haplotype resolved *de novo* genome assembly at the chromosomal level. The resulting genomes of HAP1 and HAP2 have a total size of 696 Mb and 673.44 Mb, respectively. The genome annotation of HAP1 identified 23,295 protein-coding genes and HAP2 had 23,227 protein-coding genes. Benchmarking Universal Single-Copy Orthologs (BUSCO) analysis showed completeness scores of 99.7% for the genome and 99.6% for the proteome for HAP1, and for HAP2 had a 99.6% and 99.5%, respectively. This could be used as the reference genome for resequencing and genotyping the genomes of Australian mulloway populations. This will help to understand the genetic structure and evolution of mulloway populations from various locations of the Australian coast. This data will be of use in the management of mulloway fisheries across Australia including an understanding of connectivity of wild populations and for broodstock collection and stocking programs for fisheries enhancement initiatives.

## Acknowledgements

This study was funded by the Bioplatforms Australia and the Minderoo Foundation under the Australian Fish Genomics Initiative (AGFI) (accession: PRJNA1098053). Computational resources were provided by Pawsey Supercomputing Research Centre, on their Setonix supercomputer. The authors thank Dr. Sophie Mazard for organizing the genome sequencing with AGRF.

