## Supplementary Table S1 for "Haplotype-resolved genome assembly of the Australian mulloway (*Argyrosomus japonicus*)"

**Table S1**. OceanGenome-ref-genomes pipeline (v. pre-release), programs used in order with versions from the successful run of the pipeline, adapted from Minderoo OceanOmics Centre GitHub repository(OceanOmics OceanGenomes ref).

| **Program** | **Function** |
| --- | --- |
| HiFiAdapterFilt (Sim, et al. 2022) | Removes adapter sequences (HiFi data) |
| FastQC (Andrews 2010) | Read QC (HiFi data) |
| Meryl (Rhie, et al. 2020) | K-mers count |
| GenomeScope2 (Vurture, et al. 2017) | genome size estimation |
| hifiasm (Cheng, et al. 2021) | Assemble (HiFi data) |
| Gfastats (Formenti, et al. 2022) | stats Assembly (HiFi data) |
| BUSCO (Tegenfeldt, et al. 2025) | Gene Assembly QC |
| Merqury (Rhie, et al. 2020) | K-mer Assembly QC |
| Samtools (Danecek, et al. 2021) | Index & Sort |
| BWA (Li and Durbin 2009) | index assembly & align (Hi-C data) |
| Pairtools (Abdennur, et al. 2024) | Map pairs |
| YaHS (Zhou, et al. 2023) | Scaffold |
| fcs-gx (Astashyn, et al. 2024) | QC Scaffold |
| Tiara (Karlicki, et al. 2022) | QC Scaffold |
| BBMap (Bushnell 2014) | Filter decontaminated scaffolds |
| Minimap2 (Li 2018) | Coverage tracks |
| Bedtools (Li 2018) | Coverage tracks |
| Tidk (Brown, et al. 2025) | Telomere locations |
| PretextMap (PretextMap 2026) | Pretext maps |
| PretextGraph (PretextGraph 2026) | Insert coverage tracks into pretext |
| MultiQC (Ewels, et al. 2016) | QC raw reads |
